# Acute Ethanol Exposure Triggers Src Kinase Hyperactivity in a Defined Population of Developing Human and Mouse Cortical Neurons

**DOI:** 10.64898/2026.12.24.776640

**Authors:** Joslyn Doupe, Brian Howell, Eric Olson

**Affiliations:** Department of Neuroscience and Physiology, SUNY Upstate Medical University, Syracuse, NY, USA; Developmental Exposure Alcohol Research Center, Binghamton University, Binghamton, NY, USA

**Keywords:** Fetal alcohol spectrum disorder, Cortical development, Doublecortin, Cerebral organoids, Src, Golgi

## Abstract

Fetal alcohol spectrum disorder (FASD) is the leading preventable cause of human intellectual disability, yet the mechanisms responsible for its neuropathology are not fully defined. Acute ethanol exposure rapidly induces protein tyrosine hyperphosphorylation in the developing mouse embryonic cortex. Critically, this ethanol exposure blocks Reelin signaling, which normally activates Src Family Kinases (SFKs), and promotes dendritic development and cortical layer formation. The ethanol-induced hyperphosphorylation response is blocked by inhibitors of SFKs both in vivo and in vitro. To determine which of the three SFK family members expressed in the developing cortex accounts for this response, genetic dissection was necessary. We now find that cortical explants generated from *Src* knockout embryos are resistant to ethanol-induced hyperphosphorylation, indicating that Src is the primary SFK responsible for hyperphosphorylation. Human neurons in cortical organoids also exhibited ethanol-induced hyperphosphorylation, which was blocked by pretreatment with the SFK inhibitor PP2. Further immunohistochemical analysis revealed that the ethanol-induced hyperphosphorylation localized predominantly within regions enriched for Doublecortin (DCX+) immature neurons both in mouse explants and human cortical organoids. DCX expression identifies immature postmitotic neurons undergoing migration and neurite outgrowth, which are both disrupted by ethanol exposure. Ethanol exposure, PP2 application and Src deficiency all produce a convergent Golgi compaction phenotype that may underlie established apical dendritic deficits. Together, these findings identify a specific population of developing cortical neurons in both mice and humans that are sensitive to ethanol-induced Src hyperactivity, highlighting a potential cellular vulnerability underlying FASD neuropathology.

## Introduction

Fetal Alcohol Spectrum Disorders (FASD) are a group of disorders that are characterized by behavioral and cognitive impairments that result from maternal alcohol consumption during pregnancy [1]. Structural changes in the brain such as loss of corpus callosum volume, damage to the basal ganglia, and decreased growth of the cerebellum [2] have been identified and could contribute to the cognitive symptoms. On a cellular and circuit level, the disrupted functionality of the brain is likely due to impairment of multiple neurodevelopmental processes including neural induction, proliferation, migration, synaptogenesis and white matter formation [1, 3–5].

Our goal has been to understand the acute effects of alcohol exposure on the development of axons and dendrites. It is well established that axonal growth cones stall within 5 minutes of ethanol exposure [6–8]. Similarly, our prior work showed a rapid stalling of apical dendritic growth occurring within minutes of ethanol exposure, accompanied by decreased extension of the Golgi apparatus into the apical dendrite. The rapidity of these cellular responses suggested that ethanol (EtOH) exposure might rapidly disrupt signaling. Additionally, these dendritic responses after ethanol exposure shared features with dendritic disruptions seen in Reelin-deficient mice, suggesting that ethanol may act on the Reelin signaling pathway. This hypothesis led to the identification of a rapid tyrosine phosphorylation response after just 10 minutes of ethanol exposure in primary cortical mouse cultures [9] and after 15 minutes in utero after maternal dosing. This tyrosine hyperphosphorylation was transient and was not apparent after 2 hours [4]. During this dephosphorylation period we found that the Reelin signaling pathway, which is critical for both dendritogenesis and cortical layer formation [9], could not be activated by application of Reelin in vitro, supporting the hypothesis. These previous studies also found that pretreatment with Src Family Kinase (SFK) inhibitor PP2 *in vitro* or dasatinib *in vivo* blocked the ethanol-induced tyrosine hyperphosphorylation in mice [4, 9]. This SFK blockade is interesting regarding Reelin signaling, as Reelin ligand binding to its receptors activates both Src and Fyn, which are essential for Reelin signal transduction and are partially redundant. Since there are no inhibitors that target individual SFKs and at least three SFKs are expressed at this time point in development, we utilized immunoprecipitation to identify that the activation loop of Src but not Fyn was phosphorylated after ethanol exposure [9]. However, this prior immunoprecipitation result is not conclusive in identifying the responsible SFK since we only examined two family members at a defined time point after exposure making it possible that other SFKs might be involved or activated in different time frames.

In addition to the uncertainty of the identity of the critical kinase(s), it is also unclear how this response generalizes to other species including humans. Ethanol responses are species-dependent [10], for example, we found that Swiss Webster embryonic neurons show an elevated and more rapid phosphorylation response than C57BL/6J embryonic cortical neurons [4]. Thus, for this aberrant phosphorylation response to be relevant to potential human pathology, it is critical to determine whether such a response actually occurs in human cortical neurons.

In this study, we examine whether this ethanol response occurs in Src knockout (KO) mice and whether a similar response occurs in developing human cortical neurons. We find a significant reduction of the hyperphosphorylation response in the Src KO compared to both heterozygous and wild-type cortical explants. Interestingly neurons in the Src KO explants showed altered Golgi morphology, independent of ethanol exposure, confirming the importance of this SFK in Golgi positioning [11, 12]. We next show that human cerebral organoids exposed to ethanol had a significant increase in phosphotyrosine (pY) immunosignal at 15 minutes and returns to baseline by 45 minutes. This response was SFK-dependent as it was blocked by the SFK inhibitor PP2. Similarly, human cerebral neurons show altered Golgi morphology following ethanol exposure. Finally, using immunohistochemistry (IHC) we find that the tyrosine hyperphosphorylation is localized to regions enriched for DCX+ immature neurons in both our mouse and cerebral organoid model. DCX+ immature neurons represent a population of neurons undergoing migration, neurite outgrowth and Golgi elongation into the apical dendrite, all of which we have shown are disrupted following ethanol exposure [4, 5, 9]. Collectively, the findings suggest that DCX+ neurons are a population selectively vulnerable to ethanol-induced Src dysregulation in both mouse and human cortical neurons.

## Methods

### Animals

All animal procedures were performed in accordance with the Institutional Animal Care and Use Committee of SUNY Upstate Medical University. C57BL/6J and B6;129S7-*Src^tm1Sor^*/J mice (Jackson Laboratory) were used in this study. Heterozygous mice were mated to produce Src knockout (KO) mutant embryos. The day of plug discovery is considered embryonic day 0 (E0). Pregnant C57BL/6J mice were housed in a temperature-controlled vivarium with a 12:12-hour light-dark cycle.

### Maintenance of human induced pluripotent stem cells (iPSCs)

KOLF2.1J human induced pluripotent stem cells (iPSCs) were purchased from Jackson Laboratories (Bar Harbor, ME, USA) under approval of the SUNY Upstate Medical University Institutional Review Board. iPSCs were maintained in mTeSR Plus medium (100-0274, STEMCELL Technologies, Vancouver, Canada) using Matrigel (BD354277, Corning Inc., Corning, NY)-coated six well plates (229506, CELLTREAT). The iPSCs were fed every other day with fresh mTeSR Plus media and maintained at 37°C in humidified air with 5% CO_2_. Cells were passaged every four to six days with a split ratio of 1:6. For passaging, cells were incubated with ReLeSR (100-0484, STEMCELL Technologies) for 6 minutes and immediately aspirated. Plates were then rinsed with DPBS (Gibco, Waltham, MA) to collect cells and then cells were centrifuged. After removing the supernatant, cells were resuspended in mTeSR Plus and plated on fresh Matrigel coated six well plates.

### Generation of Cerebral Organoids from iPSCs

The generation of cerebral organoids was performed as described by Lancaster [13] using the STEMdiff Cerebral Organoid Kit (08570, STEMCELL Technologies) and accompanying protocol. Briefly, iPSCs were plated into 96-well ultra-low attachment U-bottom plates (MS-9096UZ, Sbio, Constantine, MI) with EB formation media and maintained for 5 days before being transferred to Costar 24-well ultra-low attachment plates (#3473, Corning) with induction media. On day 7, EBs were embedded in Matrigel (#354277, Corning) and transferred into a 6-well ultra-low attachment plate with expansion media. On day 10 the EBs were transferred into maturation media and placed on an orbital shaker in the incubator. Media was refreshed every 4 days and organoids were analyzed at 50 days in vitro (DIV).

### Explants

Whole hemisphere explants were set up as described in [14]. Briefly, E15 embryonic cortical hemispheres were cultured medial side down on collagen-coated PTFE filters with 3µm pores (Corning) in BrainPhys supplemented with 1% G5 (Thermo Fisher, Waltham, MA), 1% Penicillin-Streptomycin (Thermo Fisher), 1X Sm1 (STEMCELL Technologies), 2mM glucose, and 1mM N-acetyl-L-cysteine (NAC; Thermo Fisher). Explants were maintained in a high oxygen environment (95% O_2_/5% CO_2_) at 37°C continuously before experimentation.

### Ethanol Exposure & Pharmacology

Cerebral organoids were exposed to 0.5% ethanol for 15 minutes at 50 DIV. Ethanol or control (H_2_O) was added to organoid media and plates were returned to the incubator for 15 minutes. For SFK inhibitor experiments, 40µM PP2 (SFK inhibitor) or 40 µM PP3 (inactive control) was added to the media 1 hour prior to ethanol or control treatment. Immediately after the 15-minute incubation, organoids were drop-fixed in 4% paraformaldehyde (PFA) for 30 minutes. Similarly, whole hemisphere mouse explants were exposed to 0.5% ethanol for 15 minutes and either drop fixed in 4% PFA for 1 hour prior to immunohistochemical processing or prepared as lysates for western blot analysis.

### Western Blot

E15 cortical explants or cerebral organoids were collected in radio immunoprecipitation assay (RIPA) buffer (50mM Tris-HCl, 1% NP40, 0.25% Na-Deoxycholate; 1mM EDTA, pH7.4) with added protease inhibitors (Protease Inhibitor Cocktail, P8849 Sigma-Aldrich, St. Louis, MO) and phosphatase inhibitors (1mM Na_3_VO_4_; 1mM NaF, both from Sigma-Aldrich) following ethanol exposure. All samples were loaded into 4-15% Mini-PROTEAN TGX Precast Protein Gels (#4561085 Bio-Rad Laboratories, Hercules, CA) and transferred to 0.45 µm nitrocellulose membranes (#1620115 Bio-Rad). Membranes were then stained with Revert 700 Total Protein Stain (LI-COR Biosciences) and scanned using ODYSSEY system (Odyssey CLx, LI-COR Biosciences, Lincoln, NE). Membranes were rinsed in TBS and incubated in blocking buffer (50mM Tris, 150mM NaCl, 0.2% Tween 20, 0.5% Triton X-100) for 1 hour at room temperature followed by overnight incubation with primary antibody (mouse anti-pY99 1:1000, Santa Cruz Biotechnology, Dallas, TX) at 4°C. Following this, membranes were washed in TBS and incubated in HRP secondary antibody for 2 hours at room temperature. Membranes were then rinsed in TBS and incubated with Radiance Q Chemiluminescent substrate (#AC2101 Azure Biosystems, Dublin, CA) for 2 minutes and imaged on the Cytiva system (Amersham ImageQuant 800, Marlborough, MA).

### Immunohistochemistry

Organoids were drop fixed in warm 4% PFA for 30 minutes and then immediately stained in 1:1000 diluted methylene blue for 5 minutes to facilitate later localization during cryosectioning. Organoids were washed twice with PBS and transferred to a well with 10% sucrose for 20 minutes at 4°C before being transferred into 30% sucrose solution overnight at 4°C. The following day organoids were embedded in Tissue-Tek O.C.T. compound (#270050, Ted Pella, Inc. CA, USA) and placed in the -80°C overnight. The tissue was then sectioned at 20 µm with a cryostat (CryoStar NX50, Thermo Scientific, MA, USA) and thaw mounted on Superfrost Plus slides (#12-550-15, Fisher Scientific, Waltham, MA). Whole hemisphere mouse explants were drop fixed in 4% PFA and embedded in 10% bovine gelatin (#G9382 Sigma-Aldrich) and prepared as 100µm vibratome sections. Mouse and cerebral organoid sections were blocked and permeabilized for 1 hour in blocking buffer comprised of PBS with 0.5% Triton X-100 (Sigma-Aldrich), and 2% bovine serum albumin (also Sigma-Aldrich). Primary antibodies were prepared in blocking buffer at 1:500 Rabbit anti-Ki67 (AB15580, Abcam, Cambridge, MA), 1:500 Rabbit anti-DCX (gift from Dr. Christopher Walsh, Children’s Hospital, Boston, MA), 1:200 Rabbit anti-Tbr1 (#Ab9616, MilliporeSigma, Burlington, MA), 1:500 Mouse anti-CR50 (MBL International, Schaumburg, IL), 1:200 Rabbit anti-Tbr2 (#Ab23345, Abcam), 1:500 Rat anti-CTIP2 (#Ab18465, Abcam), 1:1000 Mouse anti-GM130 (BD Biosciences, Milpitas, CA), 1:1000 Rabbit anti-RCAS1 (Cell Signaling, Danvers, MA), and 1:1000 Mouse anti-pY99 (Santa Cruz Biotechnology, Dallas, TX). Primary Antibodies were incubated overnight at 4°C. Donkey anti-species IgG conjugated with Alexa Fluor 488, Alexa Fluor 555 or Alexa Fluor 647 (Jackson ImmunoResearch, West Grove, PA) were used as secondary antibodies at 1:500. Hoechst 33342 (stock 10 mg/mL, Millipore-Sigma, Burlington, MA) was also added at 1:500 to secondary antibody solution to visualize cellular nuclei. Secondary antibodies were incubated for 1 hour at room temperature. Finally, slides or free-floating sections were rinsed in PBS and coverslips were mounted with Fluoromount-G (#0100-01, Southern Biotech, Birmingham, AL). Images were collected with a Leica SP8 confocal microscope using a 20X, 0.75 NA air objective (Advanced Fluorescence Imaging Core, SUNY Upstate Medical University, Syracuse, NY).

### Quantification and Statistical Analysis

Graphing and statistical analyses were performed in GraphPad Prism (GraphPad Software, Boston, MA). Quantification was performed using FIJI [15] ROI intensity measurements. A minimum of three embryos or organoids were analyzed for each experiment in each condition. Data are presented as the mean ± SD. For quantification of the tyrosine phosphorylation after ethanol exposure, the average pY99 signal intensity of an entire organoid section was measured and normalized to the total Hoechst immunofluorescence. Statistical significance was determined by unpaired t-test between treated and control or One-Way ANOVA with Dunnett’s multiple comparisons post hoc test or Two-way ANOVA with Šídák’s or Tukey’s post hoc test using GraphPad Prism. To quantify the tyrosine phosphorylation after ethanol exposure in E15 cortical explants, the mean pY99 signal intensity in a defined region of interest (ROI) was measured and normalized to the corresponding Hoechst immunofluorescence. We performed One Way ANOVAs with Dunnett’s multiple comparisons post hoc test to determine the statistical significance across groups. To quantify the Golgi apparatus disruption, the maximum length of Golgi from three fields of view within each organoid was measured. To quantify the Golgi apparatus morphology changes in the mouse, we collected 20µm z-stacks at 1µm z-steps and measured the maximum length and sphericity of Golgi RCAS1 immunosignal with FIJI [15] using the 3D Skeleton and MorphoLibJ plugins. We performed One Way ANOVAs with Dunnett’s multiple comparisons post hoc test to determine the statistical significance across groups. For western blot quantification, the signal intensity of pY99 in the entire lane of each sample was measured and normalized to the Revert 700 Total Protein signal in that lane. Statistical significance was determined by One Way ANOVA with Dunnett’s multiple comparisons post hoc test.

## Results

### Src Kinase is required for ethanol-induced tyrosine hyperphosphorylation

In a prior study we showed increased activation loop phosphorylation (Tyr416) of Src, but not Fyn, following acute ethanol exposure [9]. However, immunoblotting alone is not definitive, and developing cortical neurons express at least three distinct SFK family members (Src, Fyn, and Yes) [16] which SFK inhibitors such as PP2 and dasatinib cannot distinguish. To genetically determine whether Src is required for the phosphorylation response, we cultured whole hemisphere cortical explants [14] from E15 *Src*-deficient mouse embryos (Src KOs) and treated paired hemispheres with either vehicle (*H*_2_*O*) or 0.5% ethanol (v/v) final concentration for 15 minutes. While wildtype (Fig. 1A, 1D) and heterozygous (Fig. 1B, 1E) explants exhibited robust ethanol-induced tyrosine phosphorylation by immunohistochemical (IHC) analysis, this response was blocked in *Src* knockout explants (Fig. 1C, 1F, 1G). Immunoblotting of cortical lysates corroborated these findings, showing a significant reduction of ethanol-stimulated pY99 signal in *Src* KO lysates compared to wildtype and heterozygous controls (Fig. 1I, 1J). To further investigate the anatomical source(s) of the phosphorylation signal we performed a regional analysis of pY99 IHC signal in *Src*-deficient and wildtype embryos (Fig. 1H). Consistent with prior studies [4] the largest pY99 IHC signals are found in the marginal zone (MZ) and intermediate zone (IZ), areas of dendritic and axonal growth respectively (Supplemental Fig. 1). Following ethanol exposure, heterozygous and wildtype embryos showed increased pY99 in the cortical plate, intermediate zone and ventricular zone (Fig. 1H). However, heterozygotes show significantly less ethanol-induced pY99 in the MZ than wildtype embryos (Fig. 1H). As the MZ is where Reelin activates *Src* and *Fyn* in nascent apical dendrites [17–19], the deficit we see in heterozygotes raises the possibility that dendritically localized *Src* activity is especially sensitive to *Src* expression levels.

**Figure 1.**
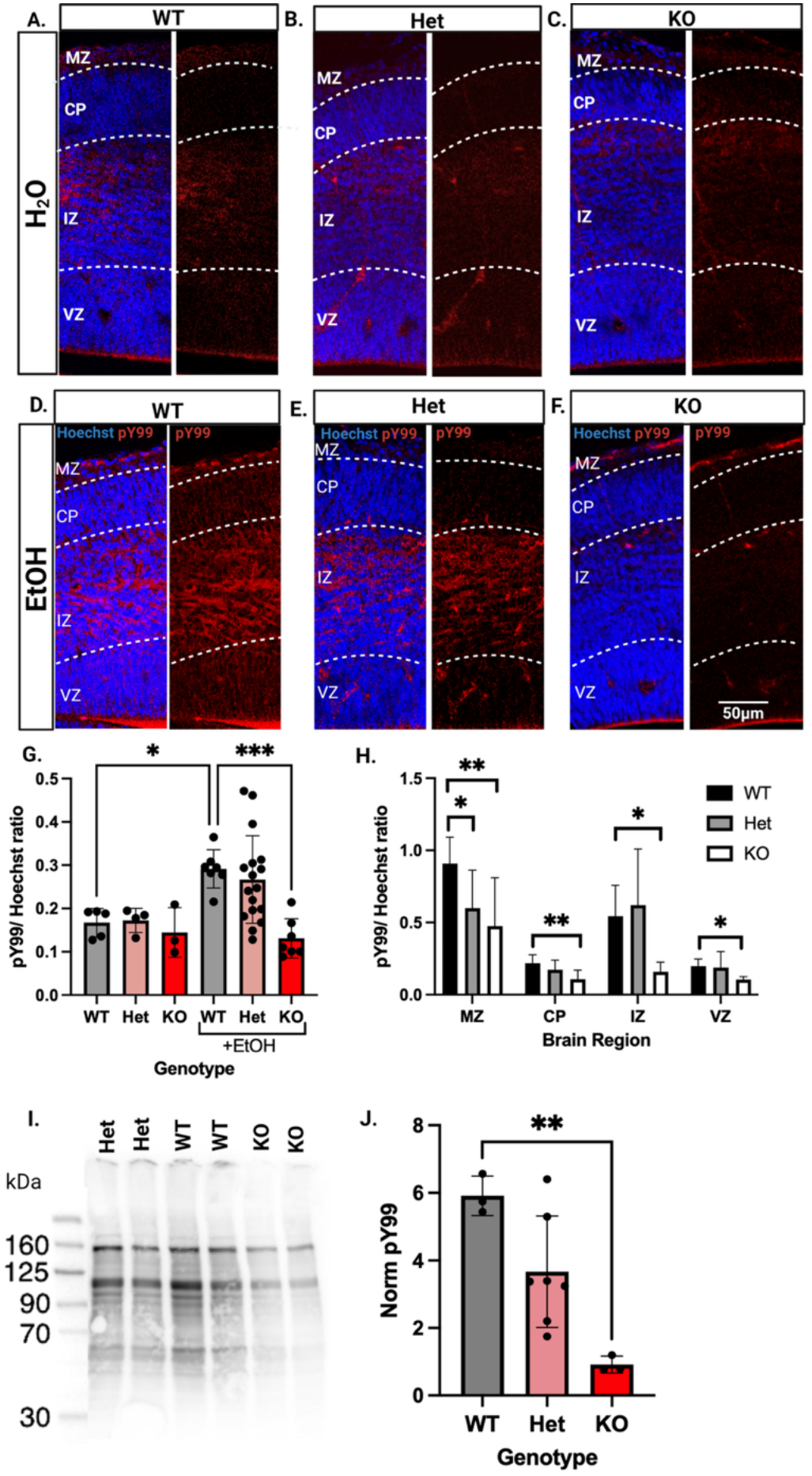
Src is required for ethanol-induced tyrosine hyperphosphorylation. E15 cortical explants were exposed to (A-C) water or (D-F) 0.5% ethanol (EtOH) for 15 minutes and immunostained for phosphotyrosine (pY99). In comparison to Src WT or Src Het embryos, Src KO embryos showed no increase in pY99 expression following exposure. Scale bar 50μm (G) Quantification of pY immunostaining fluorescence intensity following 15 minutes of H2O or 0.5% EtOH exposure show no increase in pY99 in Src KO embryos following exposure. Statistical determination by one-way ANOVA F(5, 37)=6.175 with Šídák’s post hoc test, p=0.0003. *p<0.05, ***p<0.001. (H) Regional quantification of pY immunofluorescence following 15 minutes of 0.5% EtOH exposure across genotypes. Statistical determination by two-way ANOVA with Tukey’s post hoc test MZ F(2,27)=5.222, CP F(2,27)=6.003, IZ F(2,27)=6.207, VZ F(2,27)=3.251, *p<0.05, **p<0.01 (I) pY99 Western blot of lysates from WT, Het and KO explants after 15 minutes treatment with 0.5% EtOH (2 explants of each genotype). (J) Quantification of western blot revealed significantly less pY99 signal in KO embryos compared to WT or Heterozygotes F(2,10)=11.02, p=0.0030 **p<0.01.

### Src KO mice display altered Golgi morphology

Prior immunoblotting studies of embryonic cortical lysates showed that ethanol exposure causes a transient tyrosine hyperphosphorylation that declines in the continued presence of ethanol, such that by 1 hour little or no tyrosine-phosphorylated protein is detected[4, 9]. Prior work attributes this effect to dephosphorylation, as total Src, Cofilin, and Dab1 levels remain stable despite reduced phosphorylation across the ethanol exposure timeline[9]. However, we cannot exclude protein degradation altogether, given ethanol has been shown to induce polyubiquitination and proteasomal degradation in the rodent cortex [20]. During this period of dephosphorylation, Reelin signaling is impaired: recombinant Reelin fails to elicit normal tyrosine phosphorylation of Dab1 by Src and Fyn [9]. Altered Golgi morphology is also observed during this period [4, 5], suggesting that dephosphorylation and reduced SFK activity, rather than the initial hyperphosphorylation, alter Golgi morphology [5]. To determine whether the absence of Src alters Golgi morphology, we immunostained untreated E15 *Src*-deficient explants for RCAS1, a transmembrane Golgi protein, and measured the maximum length of the Golgi (Fig. 2A). Maximum Golgi length reflects elongation into the leading process and apical dendrite, and Golgi deployment is required for cell polarity and directional dendritic growth [5, 21–25]. *Src*-deficient explants, even those lacking only one copy of Src, displayed decreased maximum length (Fig. 2B), a morphology similar to that of ethanol-treated WT explants [5]. This dose dependence suggests that the Golgi phenotype caused by ethanol or SFK inhibition with PP2 [11] may be specifically due to loss of Src activity, since Fyn is also expressed in these cells yet apparently cannot compensate for Src deficiency. Thus, Src is likely the critical SFK regulating Golgi extension in the leading process / apical dendrite during development.

**Figure 2.**
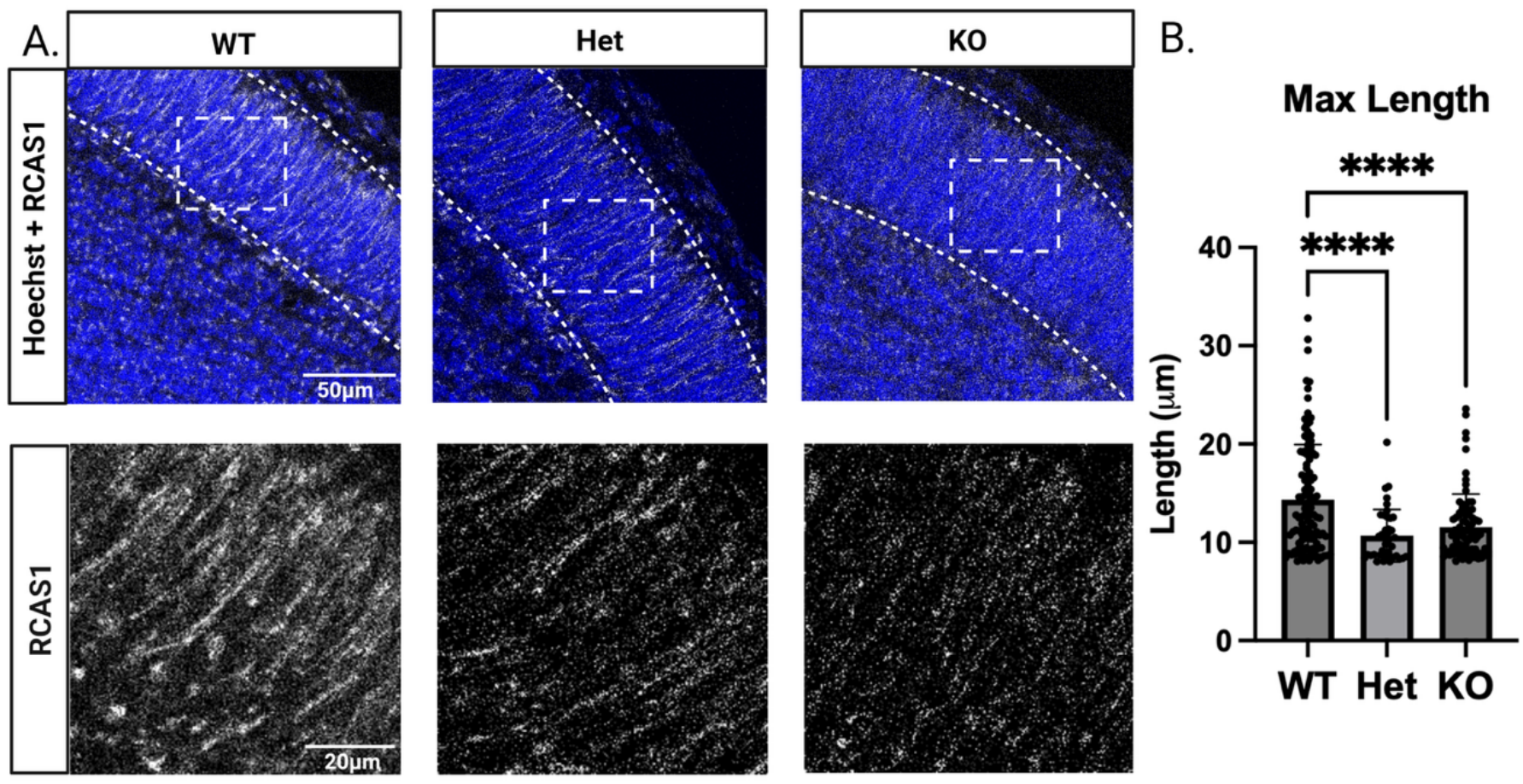
Mice lacking Src have altered Golgi morphology. (A) Representative images of RCAS1 immunohistochemistry of Src wildtype, heterozygous and knockout E15 mouse cortex. Dashed boxes represent areas enlarged. (B) Maximum Golgi length quantification. Statistical determination by one-way ANOVA with Dunnett’s multiple comparisons post hoc test F(2,228)=12.82, p<0.0001. ****p<0.0001. Scale bars 50μm and 20μm.

### Human Organoids display cell types consistent with those found in the mouse cortex

Ethanol sensitivity differs even among inbred mouse strains, so a response in the mouse cortex does not guarantee a similar response in human cortex or relevance to human pathology. To determine whether human embryonic neurons show the same biochemical response to ethanol, we tested the ethanol response in human cerebral organoids derived from induced pluripotent stem cells [26]. Because organoid maturation varies with the protocol and between laboratories, we first determined which time point in our protocol corresponded to E15 mouse cortical development, focusing on cellular composition. We performed immunohistochemistry across the differentiation period using markers of neural differentiation and compared the organoid expression patterns to those of the E15 mouse cortex. We found that 50DIV organoids displayed the same cell types and approximate cellular localizations seen in the E15 mouse cortex. Ki67+ proliferating progenitors lined the organoid “rosettes”, thought to be equivalent to the cortical ventricular zone (VZ) (Fig. 3A). Just outside the rosettes were Tbr2+ intermediate progenitors, consistent with their position in the subventricular zone (SVZ) of the mouse cortex (Fig. 3A, 3B). This region also contained DCX+ expressing cells, a marker of postmitotic immature neurons, in both the organoids and the mouse cortex. The deep-layer markers Tbr1 and Ctip2, which are enriched in layer 6 and layer 5 neurons respectively [27–29] were found outside the rosettes and generally superficial to the Tbr2+ signal (Fig. 3A,B), approximately paralleling the more precise spatial distribution in the developing mouse cortex. Finally Reelin+ Cajal-Retzius neurons were generally found in the outermost layer of the organoids, consistent with their established localization in mouse and human cortex [30, 31] (Fig. 3A,B). Collectively, these IHC analyses indicate that 50DIV organoids are similar in maturation to the E15 mouse cortex and provide a developmentally matched stage to test for an ethanol response.

**Figure 3.**
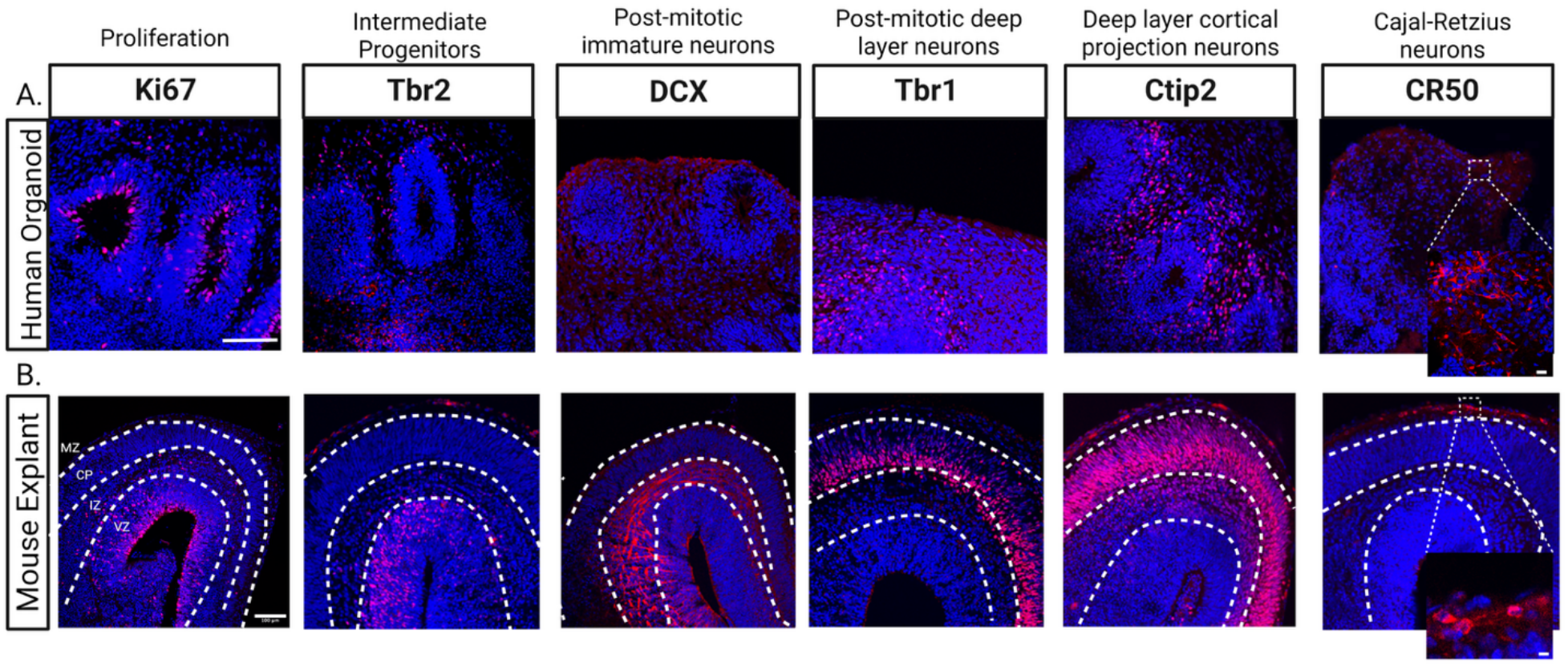
Comparison of Cell Types in 50 DIV Human Cerebral Organoids and E15 Mouse Cortical Explants. (A) 50 DIV human cerebral organoid immunohistochemistry. Scale bar 100μm, offset scale bar 10μm. (B) E15 Mouse cortical explant immunohistochemistry. Scale bar 100μm, inset scale bar 10μm.

### Ethanol Increases Tyrosine Phosphorylation in Human Cortical Organoids

In our previous study, we found that phosphotyrosine levels in whole hemisphere explants derived from mouse embryos were increased following 15 minutes of exposure [4]. To explore whether this hyperphosphorylation phenomenon occurs in human cortical neurons, cerebral organoids were cultured for 50DIV and then ethanol or control (H_2_O) was added to the media to a final concentration of 0.5% (v/v). Organoids were treated for 15 minutes and drop fixed and stained for tyrosine phosphorylation (Fig. 4A, B). We found that phosphotyrosine levels increased ∼2.5-fold following ethanol exposure compared to controls (Fig. 4C). This indicates that the human embryonic cortex, like mouse embryonic cortex, shows a similar pathological tyrosine hyperphosphorylation following ethanol exposure [10].

**Figure 4.**
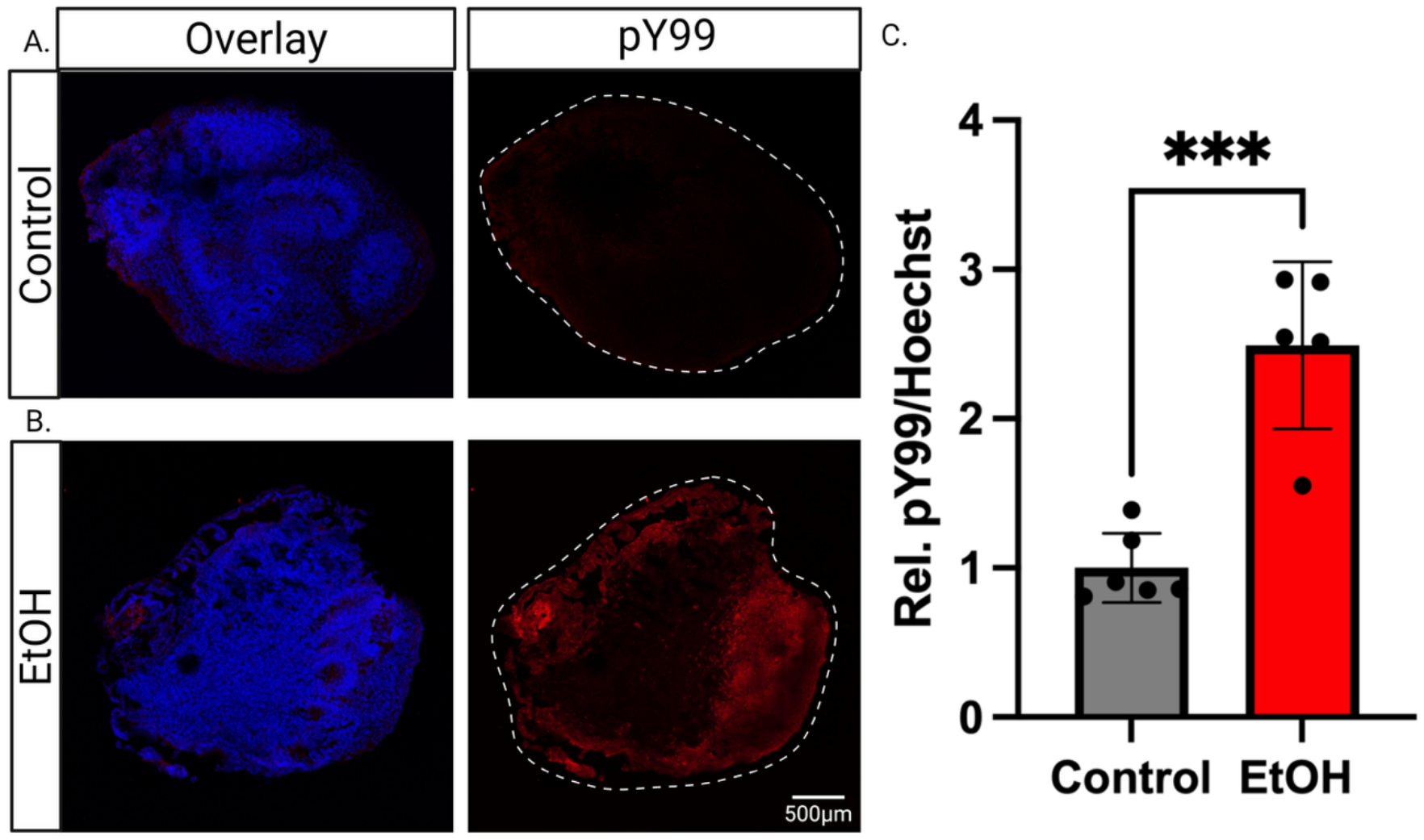
Acute Ethanol Exposure Induces Tyrosine Hyperphosphorylation in human organoids. pY99 immunohistochemistry of 50 DIV cerebral organoids after 15 minutes of (A) water or (B) 0.5% EtOH exposure. (C) pY99 average fluorescence intensity normalized to Hoechst signal measurements after 0.5% ethanol exposure for 15 minutes Statistical determination by unpaired t-test *t*(9)=5.974, p=0.0002. Scale bar 500μm. ***p<0.001

### Ethanol Exposure Causes a Rapid Time- and Dose-Dependent Increase in Tyrosine Phosphorylation in Human Cortical Organoids

Human cortical neurons develop over a far longer period than mouse neurons and can respond differently to toxins. To define the time course of the human response, we fixed cerebral organoids at successive time points following 0.5% ethanol exposure. Tyrosine phosphorylation detected by IHC peaked at 15 minutes and returned to baseline by 45 minutes despite continuous exposure (Fig. 5A, B), a timeline confirmed by immunoblotting (Fig. 5C, D). The response matches the kinetics observed in embryonic mouse cortex. To determine dose dependence, we exposed 50 DIV organoids to vehicle (*H*_2_*O*) or 0.125%, 0.25%, 0.5% or 0.75% ethanol for 15 minutes. IHC and immunoblotting revealed tyrosine phosphorylation increased at 0.125% and reached statistical significance at 0.25% and continued to rise through 0.75% (Fig. 5E–H). Thus, human cerebral organoids exhibit rapid ethanol-induced tyrosine phosphorylation comparable to mouse cortex and is evident at concentrations as low as 0.125% (corresponding to ∼0.10% w/v Blood Alcohol Concentration)—a threshold routinely exceeded during drinking episodes by mothers of children diagnosed with FASD [32–34].

**Figure 5.**
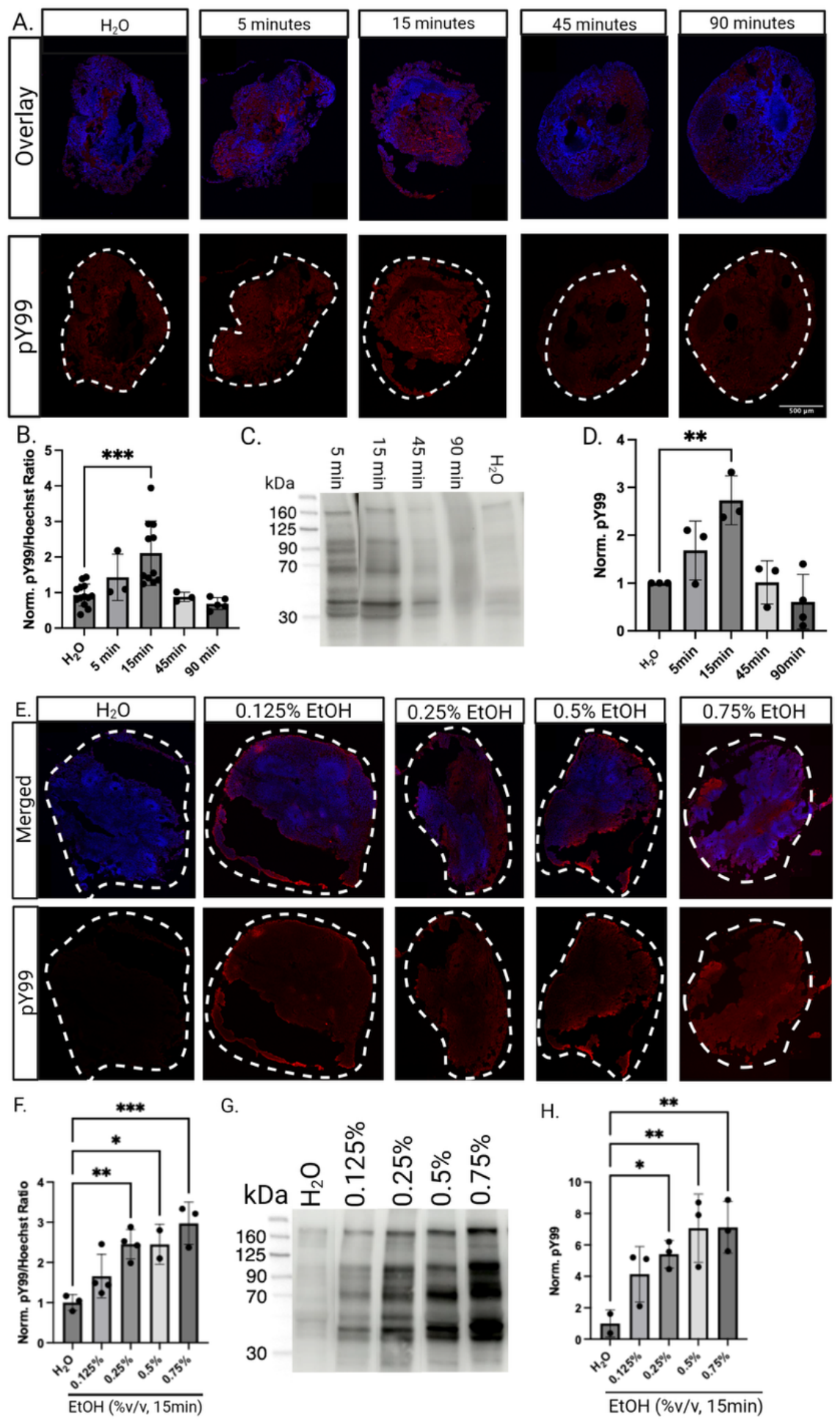
Ethanol induced tyrosine hyperphosphorylation 15 minutes after exposure. (A) Phosphotyrosine immunohistochemistry of 50DIV organoids following 0.5% EtOH exposure. (B) Quantification of fluorescent intensity of phosphotyrosine following 0.5% EtOH exposure. Statistical determination by one-way ANOVA with Dunnett’s multiple comparisons post hoc test F(4,30)=8.212, *p*=0.0001. (C) Western blot of cerebral organoids for phosphotyrosine. (D) Quantification of phosphotyrosine expression following 0.5% EtOH exposure normalized to control. Statistical determination by one-way ANOVA with Dunnett’s multiple comparisons post hoc test F(4,11)=9.233, *p*=0.0016. (E) 50DIV organoids pY99 immunolabeled EtOH dose response (F) Quantification of immunolabeled pY99 shows increase of phosphotyrosine in response to doses of EtOH. Statistical determination by one-way ANOVA with Dunnett’s multiple comparisons post hoc test F(4,9)=8.352 *p*=0.0014. (G) Dose response of EtOH induced phosphotyrosine after 15 minutes. (H) Dose response of EtOH induced phosphotyrosine after 15 minutes normalized to control. Statistical determination by one-way ANOVA with Dunnett’s multiple comparisons post hoc test F(4,9)=5.81, *p*=0.0136. ***p<0.001, **p<0.01, *p<0.05. Scale bar 500μm.

### Increased Tyrosine Phosphorylation Can be Blocked by SFK Inhibitors

To determine whether the response in human fetal neurons also depends on SFK activation, we treated cortical organoids at 50 DIV with the SFK inhibitor PP2 for 1 h before ethanol exposure. Immunohistochemical analysis showed that PP2 completely blocked the hyperphosphorylation response, whereas the inactive analog PP3 did not (Fig. 6A-C). Quantification confirmed that PP2 pretreatment reduced pY99 immunoreactivity in ethanol-exposed organoids to the level of untreated controls (Fig. 6D). These results indicate that human iPSC-derived cortical neurons undergo SFK-dependent tyrosine hyperphosphorylation in response to acute ethanol exposure.

**Figure 6.**
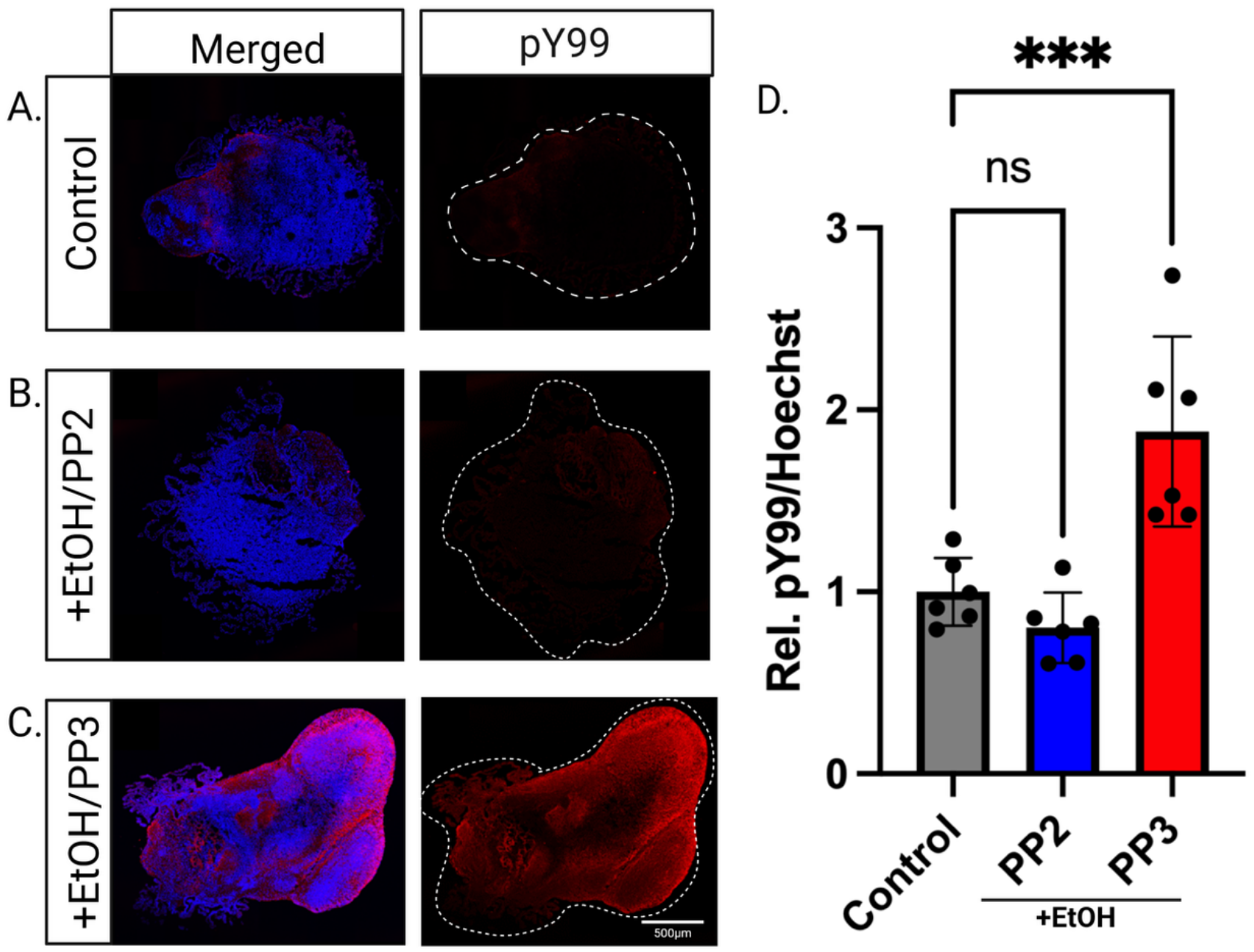
Increased Tyrosine Phosphorylation can be blocked by SFK inhibitors (A) representative images of pY99 immunohistochemistry of 50 DIV cerebral organoids following 1 hour pretreatment with water, (B) 40μM PP2, or (C) 40μM PP3 followed by 15 minute incubation in media with 0.5% ethanol (B&C) or water (A) (D) pY99 average fluorescence intensity measurements show decreased pY99 when pretreated with PP2. Statistical determination by one-way ANOVA with Dunnett’s multiple comparisons post hoc test F(2,15)= 17.17 p=0.0001. ***p<0.001. Scale bar 500μm.

### Acute Ethanol Exposure Induces Golgi Fragmentation

Previous work shows that ethanol exposure reduced extension of the Golgi apparatus into the apical dendrite and increased Golgi fragmentation in the embryonic mouse brain [5, 9]. To determine whether Golgi morphology is altered in human cortical organoids, we performed IHC using an antibody directed against the Golgi marker GM130 in both ethanol and control treated tissue sections. We found ethanol exposure reduces extension of the Golgi apparatus into the apical dendrite, as indicated by decreased maximum length (Fig. 7A, B). Interestingly, we do not see this response at 15 minutes in mouse cortex, but we see it at 15 minutes in human cortical organoids, suggesting a heightened sensitivity of human neurons.

**Figure 7.**
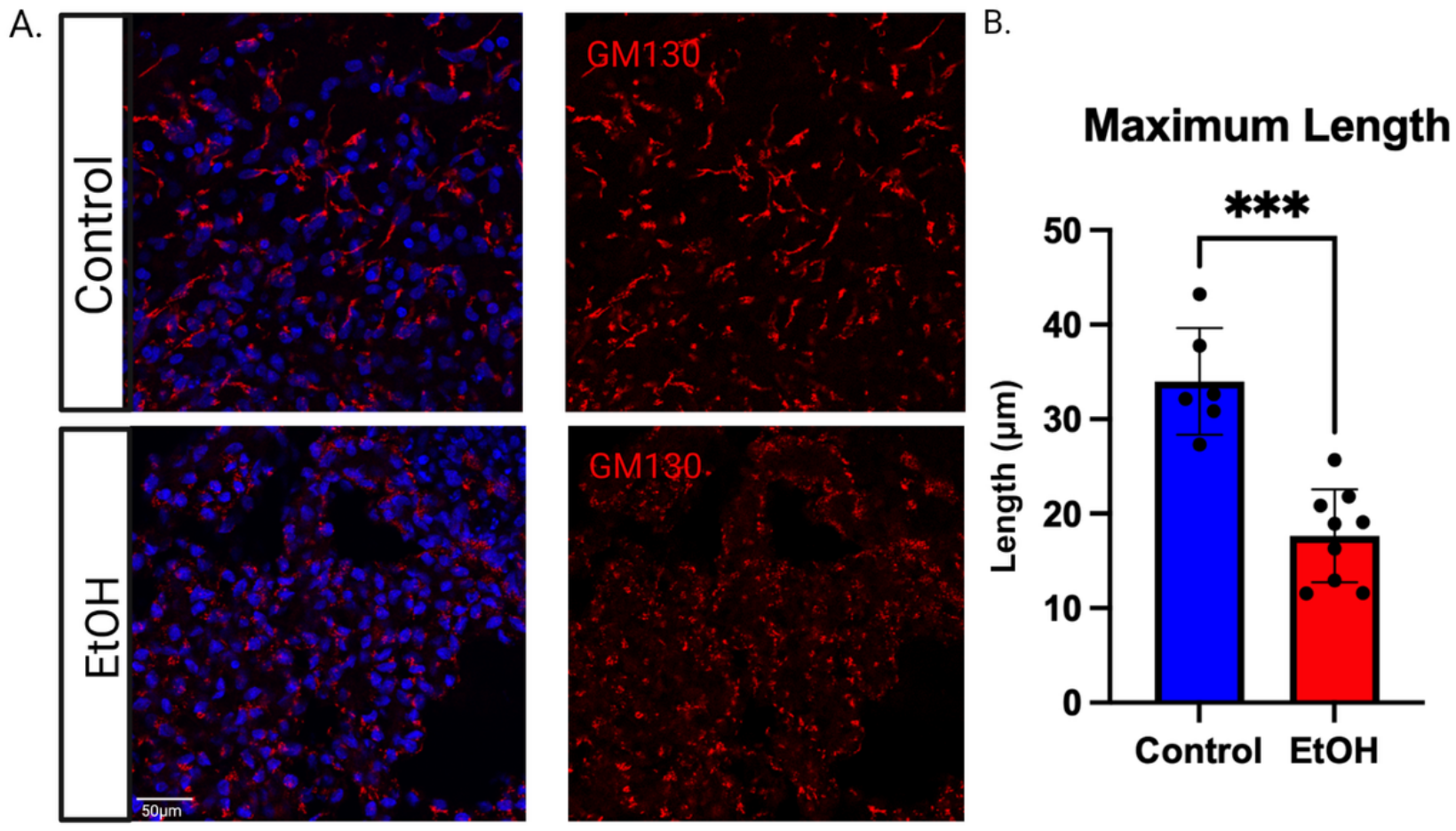
Acute ethanol exposure induced Golgi fragmentation (A) Representative images of GM130 immunostaining of 50 DIV cerebral organoids following 15 minutes water or ethanol treatment. Scale bar 50μm (B) Quantification of maximum length of GM130+ *t*(11)=5.776 ***p<0.001

### Ethanol-induced Tyrosine Hyperphosphorylation is localized predominantly to Doublecortin (DCX+) immature neurons

Our previous work showed that elevated phosphotyrosine localized to areas of active neurite outgrowth in the embryonic cortex, specifically the IZ and MZ, and that no ethanol-induced phosphotyrosine response occurred in the adult mouse cortex. These observations raise the possibility that the susceptible cell class is neurons undergoing neuritogenesis. Consistent with this model, our previous work in primary mouse cultures showed that tyrosine phosphorylation colocalized with immature neurons [4]. To further characterize the ethanol-induced tyrosine phosphorylation response, we performed pY99 and DCX IHC on sections from ethanol-exposed E15 mouse cortical explants and 50 DIV human cortical organoids. In both systems, pY99 immunoreactivity colocalized almost exclusively with DCX (Fig. 8A, B), indicating that DCX+ immature neurons are sensitive to ethanol-induced tyrosine hyperphosphorylation. DCX is a microtubule-associated protein expressed in migrating and postmigratory neurons during the period of neurite outgrowth. Notably, migration and neurite defects are among the most common pathologies in FASD [35–39]. Together, these findings suggest that DCX+ embryonic neurons may be selectively sensitive to ethanol exposure, which could explain why embryonic, but not mature, neurons are susceptible to ethanol-induced pathology.

**Figure 8.**
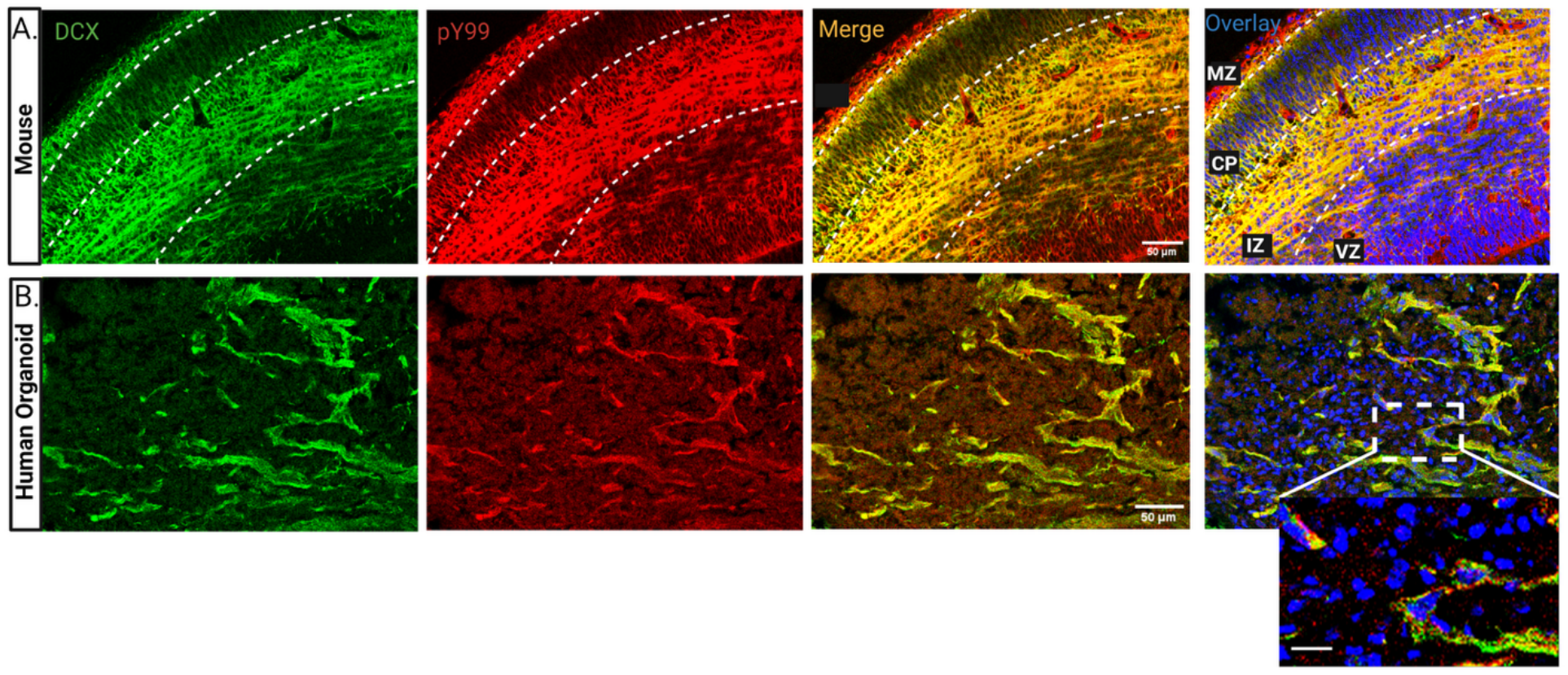
Tyrosine hyperphosphorylation is colocalized with DCX expression in (A) E15 mouse cortical explants and (B) 50DIV Human Cerebral Organoids following 15 minutes 0.5% Ethanol exposure. Scale bar 50μm, inset scale bar 10μm.

## Discussion

In this study, we define the biochemical and cell-type specificity of acute ethanol-induced tyrosine hyperphosphorylation in the developing cerebral cortex. We find that this response to ethanol is largely absent in Src knockout mice, indicating that Src is the essential ethanol-responsive kinase among the three SFKs (Src, Fyn, and Yes) expressed by these neurons [16]. We also show that a similar hyperphosphorylation response occurs in developing human cortical neurons using the hiPSC cerebral organoid model [13]. The cortical organoid response to ethanol is also SFK-dependent, as it is blocked by the SFK inhibitor PP2, peaks 15 minutes after exposure, and returns to baseline by 45 minutes, consistent with our mouse studies [4, 9]. Moreover, ethanol exposure increases tyrosine phosphorylation at concentrations as low as 0.125% in human cerebral organoids, equivalent to a blood alcohol concentration of 0.10%, a level readily achieved in Alcohol Use Disorder (AUD) [32–34]. In both mouse and human cortical tissue, the enhanced phosphotyrosine immunohistochemical signal almost entirely overlaps with doublecortin (DCX)-expressing cells [38, 39], indicating that immature neurons in a migratory and neuritogenic state are the ethanol-sensitive population. Finally, human cortical neurons in ethanol-treated organoids exhibit altered Golgi morphology like that observed in both the ethanol treated mouse cortex and in *untreated Src* KO mouse cortex, pointing to a shared cellular Golgi pathology downstream of Src kinase dysregulation.

Golgi function is critical for appropriate axonal [40, 41] and dendritic growth [22, 42] as the Golgi-dependent secretory pathway supplies membrane and membrane proteins required for process extension and helps organize the cytoskeleton in growing neurites [22, 25, 43]. In developing cortical neurons, the axon is initiated while cells migrate through the intermediate zone [44–46] and where examined, Golgi position anticipates the site of axon initiation [47–49]. Golgi disruption by Brefeldin A or ethanol exposure inhibits axonal outgrowth in culture [6, 8, 40, 50]. As the neuron continues radial migration, the Golgi apparatus pivots into the leading process [51] and elongates into the nascent apical dendrite, where somatic Golgi and Golgi outposts support dendritic growth [21, 36]. Ethanol exposure [4, 5], Reelin signaling blockade [18, 24, 52], and NMDA receptor blockade [23] all alter Golgi morphology and impair dendritic growth [5, 9, 18, 23]. Consistent with a rapid effect on membrane trafficking and cytoskeletal dynamics, multiphoton imaging has shown that growth cone filopodia stall within minutes of ethanol exposure [50], and functional inhibition of the Golgi substantially attenuates dendritic outgrowth in culture [22].

Src tyrosine kinase acts as an effector in signaling pathways governing both axonal navigation (e.g., L1-CAM [53] and EphA [54]) and dendritic growth (e.g., Reelin signaling [55]). Activation of Src causes Golgi fragmentation and vesiculation whereas loss or inhibition of Src causes Golgi compaction and altered retrograde transport from the Golgi to the endoplasmic reticulum [11, 12]. In untreated *Src* KO embryonic cortex, we observe reduced Golgi elongation into the apical dendrite, matching the ethanol-exposed phenotype [5]. Notably, untreated *Src* heterozygotes also exhibit reduced Golgi elongation (Fig. 2B) and show selectively reduced ethanol-induced pY99 in the marginal zone despite normal responses in the cortical plate and intermediate zone (Fig. 1H), suggesting that apical dendrite initiation may be especially sensitive to *Src* gene dosage, although future morphological comparisons will be required to resolve this point. These observations fit a model in which ethanol initially hyperactivates Src, causing fragmentation but subsequently silences Src activity during the dephosphorylation phase, leading to compaction after 4 hours of ethanol exposure [4, 9]. In this model, Src dysregulation and the functional impairment of the Golgi disrupt axon and dendrite growth depending on the developmental stage of the target neuron during acute ethanol exposure.

A central question raised by the knockout result is why Src is required for the ethanol response while Fyn is not, given their co-expression in cortical neurons at this time. This is particularly striking since ethanol can activate Fyn via PKA-dependent inhibition of Striatal Enriched Protein Tyrosine Phosphatase (STEP), a phosphatase that normally inactivates Fyn [56, 57]. Moreover, Src and Fyn share high sequence identity across their SH3, SH2, and catalytic domains and act redundantly in canonical Reelin–Dab1 signaling—where only *Src; Fyn* double mutants develop a full *Reeler-*like lamination phenotype [58]. Yet Fyn does not compensate for *Src* loss in either ethanol-induced phosphorylation or Golgi maintenance. Several differences between the two kinases may account for this specificity of the embryonic cortical ethanol response. First, Fyn undergoes N-terminal myristoylation plus S-palmitoylation at Cys3 and Cys6, anchoring it within detergent-resistant lipid rafts [59], whereas c-Src is myristoylated only and associates with membranes via a cluster of charged amino acids in its SH4 domain [60]. Because ethanol alters membrane packing and surface charge, Src may be especially sensitive to acute membrane perturbation. Second, a pool of c-Src resides on Golgi membranes, where it regulates morphological integrity, dynamin-2-dependent vesiculation, and KDEL-receptor retrograde trafficking [11, 12]; the reduced Golgi extension seen in *Src* heterozygotes and knockouts indicates that Fyn cannot substitute for Src in signaling Golgi extension. Third, c-Src possesses several regulatory features absent in Fyn, including a Ca^2+^/calmodulin-binding motif [61], redox-sensitive cysteines that respond to local thiol oxidation [62], and neuron-specific splice variants containing a 6- or 17-amino-acid insert in the SH3 domain that weakens intramolecular autoinhibition [63, 64]. Together, these properties distinguish c-Src from Fyn at both the plasma membrane and the Golgi apparatus and may contribute to Src’s heightened ethanol sensitivity.

The selective localization of ethanol-induced pY99 to DCX+ immature neurons in both mouse explants and human organoids (Fig. 8) may provide an insight as to why developing, rather than mature, cortical neurons are vulnerable to acute ethanol exposure [4]. DCX is a microtubule-associated protein expressed in migrating and early postmigratory neurons during neurite extension [38, 39]. Beyond stabilizing microtubules, DCX physically links microtubules to the Golgi apparatus to facilitate Golgi elongation into the proximal apical dendrite [36]. Because DCX+ neurons are actively mobilizing the Golgi into the leading process and nascent dendrite, a process regulated by Reelin and active Src signaling [18, 22, 24], their trafficking machinery may be especially vulnerable to Src dysregulation.

Comparing the response timeline in human organoids (Fig. 5A–D) with prior findings in mouse cortex [4, 9] suggest a biphasic response for ethanol-induced neuropathology. In both species, ethanol triggers a rapid pY99 peak at 15 minutes that returns to baseline or below by 45 minutes despite continued ethanol presence. In mouse cortical neurons, this post-spike dephosphorylation period corresponds to a refractory state in which exogenous Reelin fails to stimulate Dab1 tyrosine phosphorylation in vitro [9]. Furthermore, phospho-antibody array analyses of ethanol-treated primary mouse neurons indicate altered phosphorylation across additional developmental pathways (Olson laboratory, unpublished). A transient hyperphosphorylation spike followed by SFK silencing therefore creates a window during which neurons are insensitive to extracellular cues driving neuritogenesis. In fetuses exposed to repeated binge-drinking episodes, recurrent cycles of Src hyperactivation and subsequent Reelin-signaling blockade would progressively impair axonal and dendritic development.

Testing acute ethanol exposure in developmentally matched 50DIV cerebral organoids alongside E15 mouse explants (Fig. 3) also establishes that this signaling response is intrinsic to developing cortical tissue rather than secondary to a maternal response. Rodents clear ethanol roughly twice as fast as humans and exhibit distinct *in vivo* blood alcohol kinetics [10, 65, 66]; direct bath application in both explants and organoids bypasses maternal metabolism and shows that peak phosphorylation kinetics (15 minutes), recovery (45 minutes), and threshold dose sensitivity (0.125% ethanol) are conserved between mouse and human cortical neurons. At the same time, human organoid neurons displayed Golgi shortening within 15 minutes of ethanol exposure (Fig. 7), whereas decreased Golgi extension in mouse cortical explants is not observed at 15 minutes but does occur by 4 hours [4, 9]. Golgi morphology timelines will also be needed to assess the magnitude of the accelerated Golgi disruption in human neurons, which could reflect differences in Src sensitivity, secretory activity, or endocytoses.

Several questions remain for future investigation. Foremost is identifying the mechanism of c-Src activation by ethanol. Testing whether lipid bilayer disruption, intracellular Ca^2+^ release, or reactive oxygen species initiate Src Tyr416 phosphorylation, alongside Src/Fyn domain-swap experiments, will clarify how ethanol selectively activates c-Src. In the human organoid system, future work should determine whether the 45-minute dephosphorylation phase blocks Reelin-evoked Dab1 phosphorylation and apical dendrite growth as observed in mouse and will help define the long-term morphological consequences of single versus repeated exposures to 0.125% ethanol across cortical cell types, further increasing relevance to FASD.

## Acknowledgements

We thank Joshua Enck, Michael Kumar, Gabrielle Nickerson, and Mohammed Anam for training and technical support. We also acknowledge the use of Google Gemini for assistance with copy-editing of the manuscript.

## Author Contributions

All authors contributed to the study design. Material preparation, data collection and analysis were performed by Joslyn Doupe with guidance from Eric Olson and Brian Howell. The first draft of the manuscript was written by Joslyn Doupe and all authors commented on previous versions of the manuscript. All authors read and approved the final manuscript.

## Approvals

All experiments were performed with the approval of SUNY Upstate Medical University IACUC and IRB.

---

**Supplemental 1.**
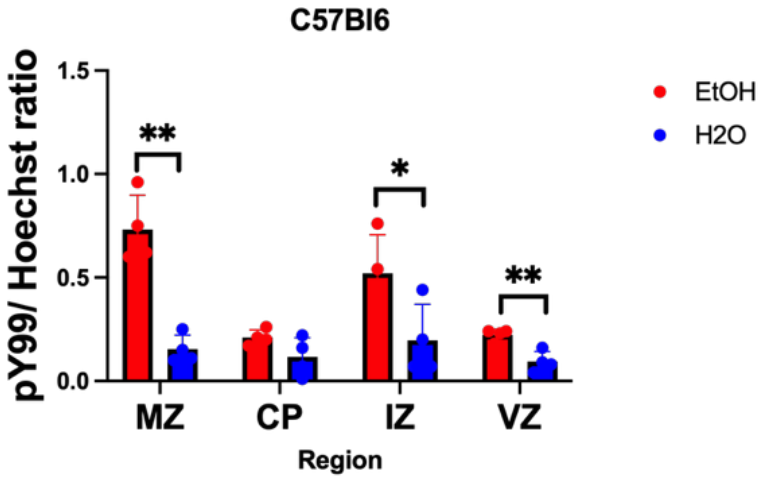
Regional quantification of E15 C57Bl/6J explants exposed to 0.5% EtOH or water for 15 minutes show EtOH increases phosphotyrosine in the MZ, IZ and VZ. Statistical determination by independent t-test for each region. *p<0.05, **p<0.01

